# The rise and fall of the glacial biosphere since the last glacial maximum

**DOI:** 10.64898/2026.12.30.777486

**Authors:** C. J. Williamson, R. Death, A. Farnsworth

## Abstract

Contemporary supraglacial environments host a unique, ice-adapted microbiome that drives carbon and nutrient cycling and enhances surface ice melt, yet its extent and distribution remains completely unconstrained during past glaciations, when this biome was likely far more extensive. Here, we reconstruct the global distribution of habitable surface ice over the past 20,000 years, revealing how deglaciation drove both a rise and fall in the associated glacial biosphere. Habitable ice reached its greatest extent not at the Last Glacial Maximum but during retreat of the Northern Hemisphere ice sheet complexes, peaking at 5.9 million km^2^ at 14.4 ka BP, ∼34-times its contemporary extent. Using *Ancylonema* glacier algae as representative of the glacial biosphere, we simulate how vastly expanded melt zones and prolonged growth seasons provided substantial opportunity for enhanced autochthonous organic carbon production on historic melting ice surfaces, potentially increasing both the supply of carbon and microbial resources to downstream ecosystems and the biological amplification of ice melt itself. From ∼13 ka onwards, continued ice loss ultimately outpaced melt-zone expansion, progressively removing and fragmenting surface ice habitats whilst shortening the seasonal opportunities for growth across the remaining ice footprint. We thus identify the contemporary glacial biosphere as a geographically and ecologically restricted remnant of a formerly extensive biome, with implications for extant biodiversity, future response to climate warming, and critical contributions to the past Earth System.

## Introduction

The melting surfaces of contemporary glaciers and ice sheets (Fig. 1a–d) host highly-adapted microbial communities^1–3^, typically dominated by bloom-forming glacier algae (Fig. 1e–g)^4,5^ and cyanobacteria^1,6^, alongside diverse bacteria^7^, archaea^8^, fungi^9^, viruses^10,11^ and other microbial grazers^12,13^. This supraglacial microbiome cycles carbon and nutrients at rates comparable to temperate freshwater habitats^14–17^, exports microbial cells^18,19^, labile organic carbon^20^ and associated nutrient resources to downstream ecosystems^1,21^, and exacerbates surface ice melt through biologically-driven albedo feedback^22–28^. Yet despite the importance of this “living skin” to the contemporary cryosphere^21,29^, its extent and distribution remain completely unconstrained during glaciated periods in Earth’s history, when the supraglacial habitat was likely far more extensive.

**Fig. 1.**
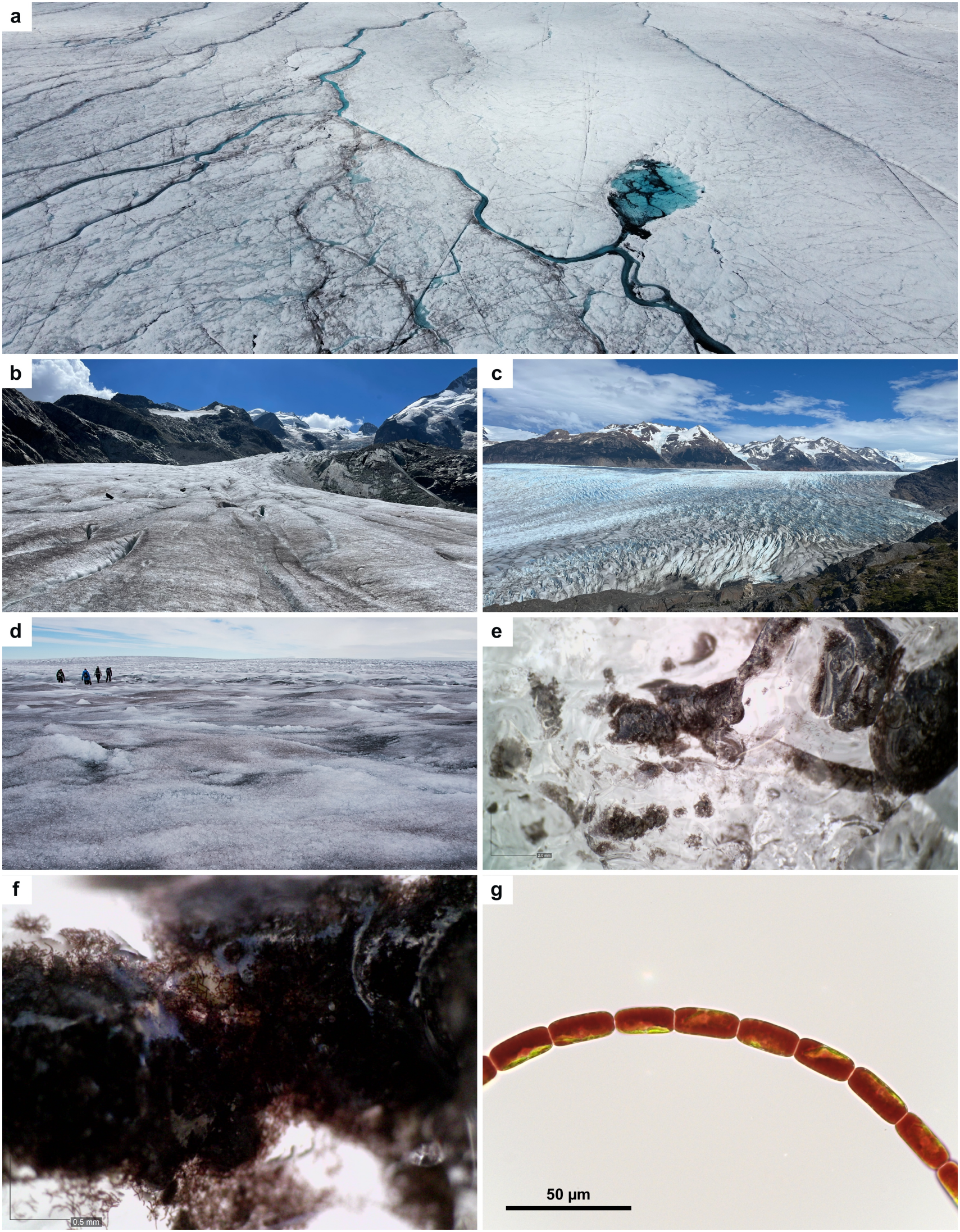
The contemporary glacial biosphere. Melting surface ice heavily colonised by abundant glacier algal blooms and their associated microbial communities in (a) the south-western Greenland Ice Sheet, (b) Morteratsch glacier, Switzerland, and (c) Glacier Grey, an outlet of the Southern Patagonian Ice Field. In (d), a conspicuous glacier algal bloom darkens surface ice at site S6 of the K-transect in southwestern Greenland (August 2016). e,f, In situ microscopy on the lower reaches of Morteratsch Glacier (August 2022), showing abundant glacier algal communities inhabiting melting surface ice crystals (e, 18.6×) and densely packed pigmented filaments forming a thick biofilm (f, 99.6×). g, Light micrograph showing individual pigmented cells of an *<u>Ancylonema nordeskiöldii</u>* filament. Scale bars, 2 mm (e), 0.5 mm (f) and 50 µm (g).

Without this baseline, the supraglacial microbiome remains missing from our understanding of the past Earth System, limiting estimates of carbon and nutrient cycling during glaciated periods and negating potentially important biological feedback to ice melt invoked in tipping-point theory ^30^. Recent low-order climate modelling identifies glacier algal darkening of the terrestrial cryosphere as a potential driver of nonlinear transitions towards a stable hothouse state under high-emissions forcing^30^. Paleoclimate modelling also suggests that processes that reduce snow and ice albedo can lower the threshold for deglaciation from globally glaciated states^31^. Reconstructing the past extent and distribution of habitable supraglacial ice is therefore essential for assessing the associated microbial contributions to biogeochemical cycling and cryosphere-climate feedback during major transitions in Earth’s history.

We do this here by reconstructing the global distribution of habitable supraglacial ice from the Last Glacial Maximum (LGM; ∼20 ka BP) to the present using the CHELSA-TraCE21K paleoclimate and ice distribution dataset, and by modelling the potential of the supraglacial microbiome across this interval. The CHELSA-TraCE21K (hereafter CHELSA) is a global paleo-climate dataset spanning 22 ka BP to 0 ka BP at 100-year intervals, providing monthly climatologies of near-surface temperature and precipitation at 30 arc-second spatial resolution, together with time-evolving palaeo-orography and glacier/icesheet surface elevation (see Methods for full description)^32,33^. The latter combines large-scale ice-sheet surface configurations from ICE-6G_C^34^ with high-resolution glacier outlines representing modern conditions from GLIMS^35^ and Last Glacial Maximum conditions from Ehlers et al^36^. Glacier extents at intermediate time points are reconstructed from the relationship between mean annual near-surface air temperature and glacier-margin position^33^ to reconstruct the time-course of glacier and ice sheet extent since the LGM.

## Results and Discussion

Global ice area declined by 63.5% from 39.63 to 14.45 million km^2^ between 20 ka BP and the CHELSA 0 ka endpoint (Fig. 2), dominated by a 90 % loss of Northern Hemisphere ice (23.32 to 2.24 million km^2^) as compared with a 25 % loss in the Southern Hemisphere (16.31 to 12.21 million km^2^). This encompassed the near-total disappearance of the Laurentide, Cordilleran, Innuitian and Eurasian ice sheet complexes (Supplementary Figs. 1 and 2) and widespread contraction and fragmentation of mountain glaciers^37^. Greenland and Antarctica retained substantial ice sheets, whereas the extensive Patagonian and New Zealand ice masses fragmented into smaller ice fields and mountain glaciers (Supplementary Figs. 1 and 3). Intervals of relative stability and apparent expansion punctuated this longer-term contraction, producing a shifting geography of ice-covered terrain.

**Fig. 2.**
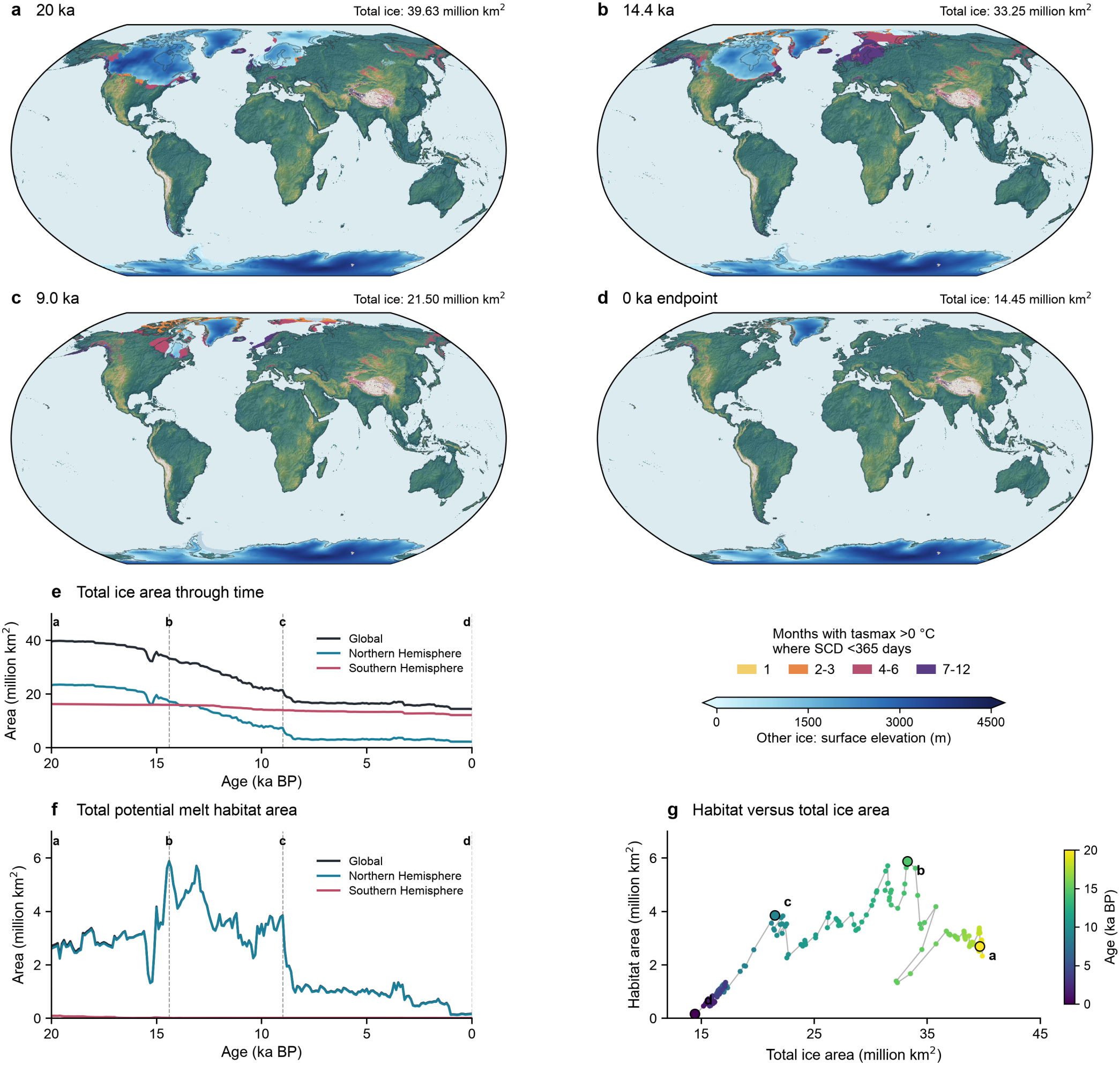
The extent and distribution of habitable surface ice since the Last Glacial Maximum. **a–d**: Reconstructed global ice extent and habitable ice at 20, 14.4, 9.0 and 0 ka BP. Habitable ice is defined as ice with fewer than 365 snow-cover days per year and at least one month with mean daily maximum air temperature (*tasmax*) above 0 °C. Colours distinguish habitats experiencing 1, 2–3, 4–6 or 7–12 above-zero *tasmax* months. Other ice is shaded by surface elevation. e,f: Total ice area (e) and habitable surface ice area (f), globally and by hemisphere over the past 20 kyr. g: The relationship between global ice extent and habitable ice area through time; lines connect successive climatologies, lettered markers identify mapped ages.

**Fig. 3.**
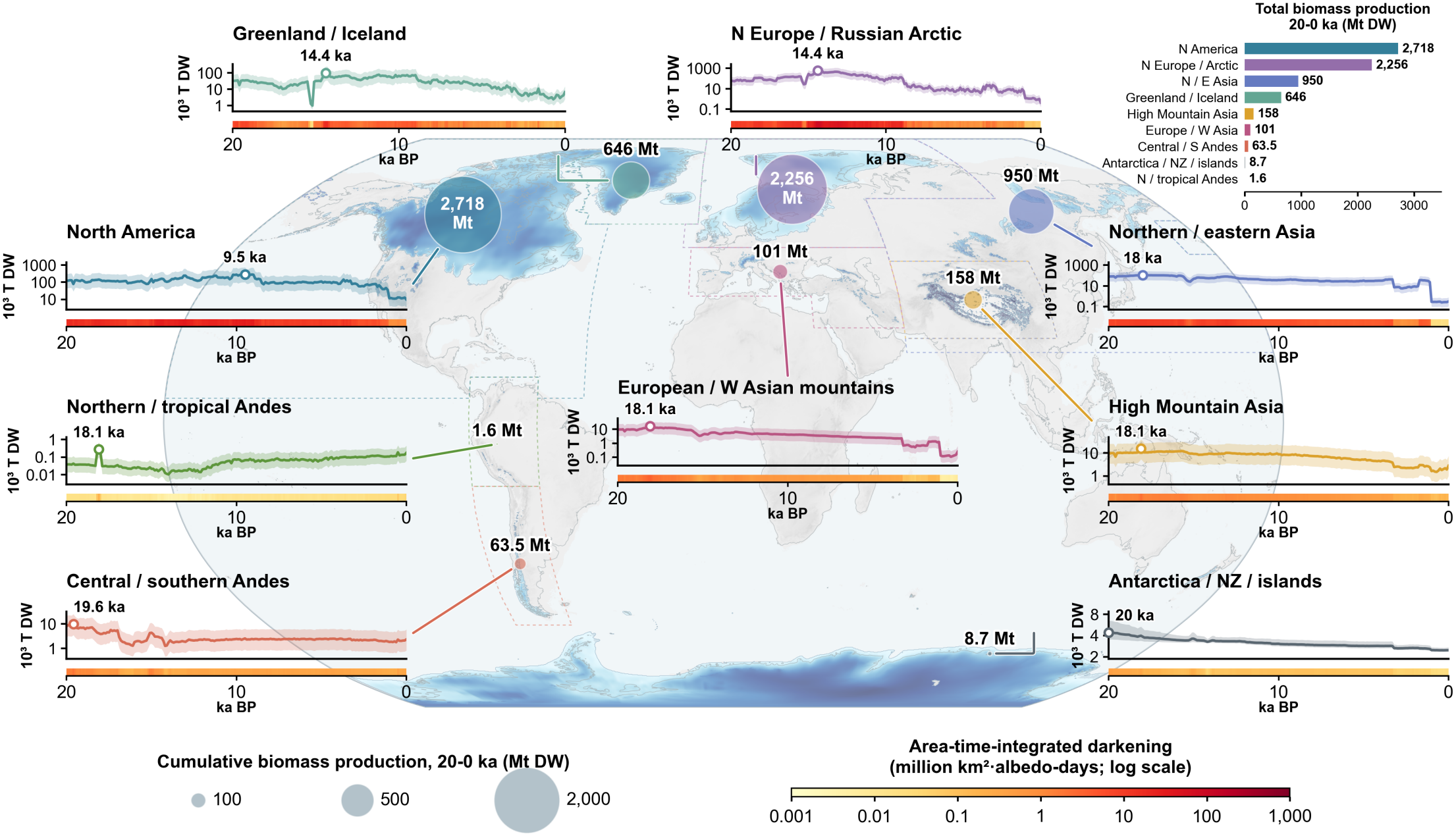
Glacier algal bloom potential, cumulative biomass production and biological ice darkening since the Last Glacial Maximum. Regional time series show annual peak standing biomass (10^3^ tonnes dry weight, DW) during a representative year for each centennial climatology from 20 to 0 ka BP. Lines and shading indicate the median and interquartile range across 64 parameter-ensemble members; logarithmic y-axis scales differ between regions. Open circles mark the maxima of the median traces, labelled by age (ka BP). Coloured circles and the ranked inset show cumulative positive net biomass production over 20–0 ka, expressed in million tonnes dry weight (Mt DW). Circle areas are proportional to regional totals. Coloured strips beneath time series show regional area–time-integrated algal darkening on a common logarithmic scale: the reduction in albedo relative to algae-free ice, summed over snow-free days and weighted by exposed habitat area (million km^2^·albedo-days per representative year). Values are medians across 36 optical scenarios driven by daily ensemble-median biomass. The background shows reconstructed ice extent and surface elevation at 20 ka BP.

Set against this global decline in terrestrial ice, we simulate a substantial distribution of habitable, melting surface ice over the past 20 kyr (Fig. 2). For this analysis, we define habitable ice surfaces as those that are seasonally snow-free and experience sustained periods of positive temperatures (Methods). Under contemporary conditions (0 ka BP CHELSA climatology), habitable ice covers just 173,000 km^2^, representing 1.2 % of the remaining 14.45 million km^2^ glacial cryosphere. Yet at its peak (14.4 and 13.1 ka BP), our simulations show that habitable ice may have covered up to 5.9 million km^2^, or ∼17-18% of the expanded (∼32 million km^2^) glacial cryosphere. This represents a total area of exposed melting surface ice comparable to that of the contemporary Amazon rainforest^38^ and equivalent to ∼40 % of the current global grounded ice extent. At these times, approximately 90% of the habitable ice experienced mean positive temperatures for at least four months of the year, analogous to the summertime melt seasons that drive substantial microbial activity across melting ice surfaces today^4^.

Yet habitable ice area is not a simple function of total ice extent over millennial time scales (Fig. 2). At the LGM, melting habitable ice was constrained by overall colder temperatures to 2.7 million km^2^ (6.8% of total ice extent), sitting just above the 20 kyr average of 2.28 ± 1.45 million km^2^ (8.4 ± 4.3% of total ice extent) despite the most abundant global ice footprint. Expansion of habitable ice was then apparent with the onset of deglaciation, whereby the intersection of widespread ice availability and warming temperatures drove habitable ice to 3.2 million km ^2^ by 15.6 ka BP and onwards to its 5.8 million km^2^ peaks at 14.4 and 13.1 ka BP. Notwithstanding significant interruptions to this trend at ∼15.3 ka BP during the Heinrich Stadial 1^39^, this expansion occurred during the progressive thinning and retreat of still-extensive northern continental ice sheets ^40^, culminating during Bølling-Allerød warming (∼14.7 – 12.9 ka BP)^41^. This warming drove rapid retreat of the southwestern Laurentide Ice Sheet accompanied by separation from the Cordilleran Ice Sheet, reorganisation of ice flow and widespread stagnation and downwasting across the Canadian Prairies^41^. Previous surface energy-balance modelling likewise indicates that Bølling warming intensified ablation along the southern and northwestern Laurentide margins^42^. Our simulations are thus consistent with an early deglacial interval in which increased seasonal ice exposure expanded potential habitable ice area even as the continental ice sheets began to contract.

Beyond ∼13 ka BP, habitat loss generally dominates over temperature increases in driving global declines in habitable ice area (Fig. 2). From 13.1 to 10.4 ka BP, simulations show an 8.9 million km^2^ decline in total ice extent accompanied by a 60% reduction in habitable ice area, from 5.71 to 2.26 million km^2^, with the Northern Hemisphere accounting for 84 % and >99 % of these losses, respectively. This interval encompasses continued Laurentide retreat across the Canadian Prairies and Great Lakes region^40^ alongside contraction of the Fennoscandian Ice Sheet towards the Scandinavian interior^43^. An initial contraction of melt zones during the Younger Dryas cooling (∼12.9 – 11.7 ka BP) was followed by renewed expansion under early Holocene warming^39^. Despite continued ice retreat, habitable ice area rebounded to 3.85 million km² by 9 ka BP, coinciding with the persistence of extensive Laurentide remnants under strong summer insolation conducive to surface ablation^44^. As during the Bølling–Allerød, warming following a cold interval thus initially favoured the expansion of habitable ice. Yet, whilst a similar proportion of global ice cover was habitable at 9 ka BP as compared to 13.1 ka BP (∼18 %), the intervening loss of 10 million km² of global ice cover reduced the absolute extent of this habitat by a third.

Subsequent Holocene retreat of major Northern Hemisphere ice sheet complexes drove rapid and sustained contraction of habitable ice to the present. Between 9 and 8.4 ka BP, total ice extent declined by 21% while habitable ice area contracted by 75% to just 0.98 million km², with North America and northern Europe and the Russian Arctic accounting for 60% and 29% of habitat loss, respectively. This magnitude of North American deglaciation is consistent with independent geological reconstructions from the North American Deglaciation Isochrones dataset (NADI-1; Supplementary Fig. 4)^45,46^. Following the loss of this continental ice cover, habitable area remained relatively stable for the next five millennia (1.05 ± 0.12 million km²), before declining in a step-wise fashion to 173,000 km² at the 0-ka CHELSA endpoint; a 97% reduction relative to 13.1 ka BP. Thus, while melting likely opened vast areas of ice to biological colonisation with the onset of deglaciation from the LGM, continued ice loss ultimately outpaced melt-zone expansion, progressively removing the habitat that likely sustained ice-adapted communities.

Assuming LGM melting ice surfaces supported similar microbial communities to today, our simulations provide a basis for estimating their potential abundance and distribution since the LGM. We focus on *Ancylonema* glacier algae (Fig. 1e–g), widespread bloom-forming primary producers of contemporary melting ice surfaces that, along with Cyanobacteria, form the basis of the supraglacial microbiome^4,26,47–50^. Their deep evolutionary history is consistent with a presence predating the interval considered here^51^, while their capacity to darken ice and enhance surface melt^25,26^ provides a mechanism through which biological activity could have amplified deglaciation^30^. To explore this potential, we force a glacier algal bloom model recently developed for the Greenland Ice Sheet (GA_BLOOM)^52,53^ with daily temperature and snow-cover reconstructed from CHELSA outputs, to simulate potential global seasonal bloom development during each centennial climatology (Methods). These idealised simulations assume an initial algal population wherever suitable ice habitat occurs and do not resolve day-to-day weather variability or dispersal constraints. They therefore provide a first-order assessment of potential biomass that habitable surface ice could have supported since the LGM rather than reconstructing realised historical communities.

We show widespread potential for glacier algal blooms since the LGM, with a markedly different regional distribution to that of the contemporary cryosphere (Fig. 3; Supplementary Figs. 5–7). Time-integrated biomass production is greatest across North America, consistent with the extensive distribution and subsequent retreat of its ice sheet complexes, followed by northern Europe and the Russian Arctic and northern and eastern Asia. Together, these regions account for approximately 86% of simulated global biomass production since the LGM. Despite Greenland’s prominence as a contemporary bloom hotspot^16,26,52^, Greenland and Iceland rank only fourth, with simulated peak standing biomass at 0 ka BP diminished by 93% relative to its late-glacial maximum. Across all nine regions, peak standing biomass coincides with maximum regional habitable ice extent, occurring at 14.4 ka BP across Greenland, Iceland, northern Europe and the Russian Arctic, but considerably later across North America (9.5 ka BP). The smaller footprints of mountain-glacier systems, though less well resolved here, support lower regional production, with biomass peaking earlier across the European and Asian mountain ranges (∼18 ka BP) before entering long-term decline. Southern Hemisphere production is also substantially lower and concentrated in the central and southern Andes, where biomass peaks at 19.6 ka BP. Thus, whilst retreating Northern Hemisphere ice sheets sustained extensive bloom potential into the early Holocene, many mountain-glacier systems had already experienced several millennia of habitat and biomass contraction.

Potential widespread autochthonous organic carbon production across historic deglaciating ice surfaces has consequences for connected ecosystems and surface ice albedo. Contemporary glacier algal blooms drive supraglacial organic carbon accumulation^16,19,54^, releasing bioavailable dissolved organic matter (DOM) into glacial meltwater^20,54^. Though our simulations are highly idealised, they suggest substantial potential for autochthonous organic carbon production on ice since the LGM that may have provided a recurrent supply of organic matter to newly exposed proglacial ecosystems (Fig. 3). Today, microbial fractions dominate total DOM exported from glaciers in regions less influenced by fossil-fuel-derived atmospheric inputs^55^. These fractions are preferentially utilised by down-stream microbial communities for secondary production and likely provide an important source of carbon to newly forming pro-glacial landscapes^56^. Seasonally renewed organic matter inputs sourced from the glacial biosphere could thus have supported emerging proglacial food webs over the past 20 kyr, linking the retreat of the glacial biosphere to ecosystem development beyond ice margins.

Our simulations likewise suggest greater potential for biological amplification of surface ice melt during past intervals of deglaciation. Dense accumulations of heavily pigmented glacier algal cells lower contemporary surface ice albedo and enhance melt^24–26,28,57^. Consistent with reconstructed biomass trajectories, radiative-transfer modelling of ensemble-median glacier algal biomass (Methods) indicates the greatest spatially integrated effect of algal darkening during retreat of the Northern Hemisphere ice sheet complexes (Fig. 3), when extensive, low-elevation melt zones with prolonged summertime melt seasons were abundant. At 14.4 ka BP, for example, the mean reduction in albedo over the snow-free season was 20.5 percentage points (range 13.2–23.7 across optical scenarios), compared with 14.7 percentage points at 0 ka. When integrated over the area of exposed habitat and the duration of exposure, the effect of algal darkening was ∼83 times greater at 14.4 ka BP than at 0 ka (Fig. 3; Methods). While we do not contend that these idealised simulations reflect the reality of specific glacier algal impacts to ice albedo since the LGM, our modelling illustrates how conditions that promote such impacts are more pervasive throughout Earth’s recent geological history. Glacier algae are also only one component of biological darkening. They co-occur with cryoconite holes and dispersed cryoconite granules that interact with changing ice physics to further lower contemporary ice albedo^28^. A well-developed glacial biosphere inhabiting substantially more extensive melt zones could thus have exerted widespread influence on surface energy balance and melt. Whether this was sufficient to influence the trajectory of deglaciation requires coupling microbial growth and radiative-transfer models with dynamic ice-sheet and General Circulation Models that account for feedback to the climate system as ice darkens. This capability does not currently exist.

Millennial-scale declines in the glacial biosphere reconstructed here reflect not only habitat loss but also changes in seasonal opportunities for growth within the remaining ice-covered landscape (Fig. 4). In the Northern Hemisphere, initial deglaciation more than doubles habitable ice area and lengthens the median productive season from 58 days at 20 ka BP to 77 days at 14.4 ka BP, supporting a nearly threefold increase in simulated seasonal biomass production. By the 0-ka endpoint, however, habitable ice area contracts by 97%, with remaining blooms occupying substantially higher elevations (median 1,326 m compared to 665 m at 14.4 ka BP) and experiencing a 69 % shortening of the median productive season to just 24 days. In the Southern Hemisphere, contraction of the seasonal growth window occurs considerably earlier, with median productive season length declining from 150 to 61 days between 15 and 14.4 ka BP, coincident with a 44% reduction in habitable ice area and an increase in median bloom elevation from 912 to 1,223 m. Despite further retreat towards higher elevations (1,469 m at 0 ka BP), the median productive season subsequently recovers to 77 days, albeit remaining approximately half that simulated at 15 ka BP. These contrasting trajectories suggest that the seasonal constraints on microbial growth associated with retreat towards higher elevations are most pronounced in the Northern Hemisphere, whereas in the Southern Hemisphere climatic amelioration may have partially offset these constraints, leaving absolute habitat loss as the predominant driver of declining biomass production.

**Fig. 4.**
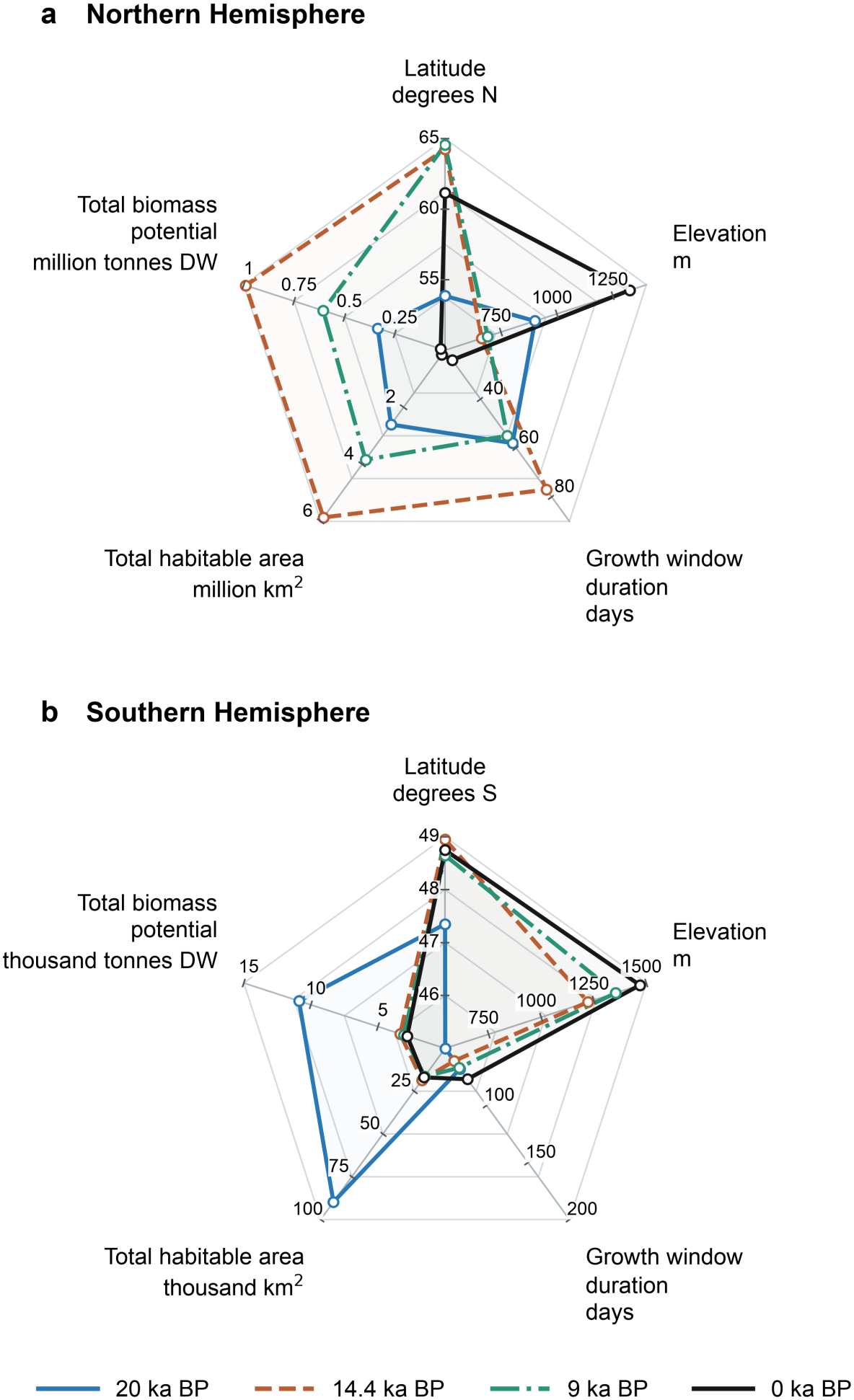
Phenology of the glacial biosphere over the past 20 kyr. a,b, Profiles for the Northern (a) and Southern (b) hemispheres at 20, 14.4, 9.0 and 0 ka BP. Axes show bloom latitude, ice-surface elevation, productive-season duration, total habitable ice area and total seasonal biomass production. Latitude, elevation and duration are ensemble medians of member-specific, ice-area-weighted spatial medians across blooming pixels. Productive-season duration counts days meeting the model’s growth conditions. Biomass production is annual positive net production summed across each hemisphere before taking the median across 64 ensemble members. Habitable area follows the native-grid snow-cover and temperature screen in Fig. 2 and is independent of ensemble membership. Model seasons run January–December in the Northern Hemisphere and July–June in the Southern Hemisphere. Axes have hemisphere-specific scales, and latitude, elevation and duration do not start at zero. DW, dry weight.

Under contemporary conditions on the Greenland Ice Sheet, glacier algal abundance increases with melt-season duration until declining temperatures and renewed snow cover terminate blooms^4,26,52^.

Glacier algae show relatively low cellular macronutrient requirements^54,58^, such that nutrient delivery from ablating ice appears sufficient to sustain dense blooms despite the apparent oligotrophy of surface ice^59^. Whether nutrient supply from melting ice could meet the demands of continued biomass accumulation throughout the considerably longer productive seasons reconstructed here for Northern Hemisphere glaciers and ice sheets during the last deglaciation remains unresolved. We postulate that additional to physiological adaptation to low nutrient availability, the paradoxical lack of detectable nutrient limitation in contemporary blooms across Greenland and elsewhere^54,60^ may partly reflect the substantial contraction of the growth season since deglaciation. Restricted contemporary growth windows may thus terminate blooms before nutrient limitation becomes pronounced. Although future warming is expected to promote glacier algal growth as melt zones expand and melt seasons lengthen^52^, our simulations place this anticipated expansion against a backdrop of millennial-scale geographical contraction of the glacial biosphere and, particularly in the Northern Hemisphere, substantially curtailed seasonal opportunities for growth.

The glacial biosphere has also experienced planetary-scale habitat fragmentation over the past 20,000 years (Fig. 5; Methods). At the LGM, lower overall habitable ice area is distributed across the fewest contiguous ice patches. As deglaciation proceeds, habitat expansion initially drives increasing connectivity, with previously fragmented habitable ice coalescing to form overall larger habitable zones. With reversal of this expansion around 13.1 ka BP, however, significant fragmentation accompanies declining habitable ice area and patch size. Although absolute patch numbers and sizes are sensitive to model resolution (0.1°; Methods), the coincidence of fragmentation and extensive habitat loss has particular ecological significance. Competition–colonisation models predict that fragmentation can promote coexistence by weakening competitive dominance when habitat is abundant, but increasingly favour extinction of superior competitors and persistence of stronger colonisers as habitat becomes scarce^61,62^. Microbial experiments likewise demonstrate that connectivity loss alone can reduce local and regional microeukaryote diversity even without reducing habitat area^63^. Deglaciation may therefore have left contemporary supraglacial communities with a legacy of population loss and restricted recolonisation, alongside divergence among populations persisting in isolation.

**Fig. 5.**
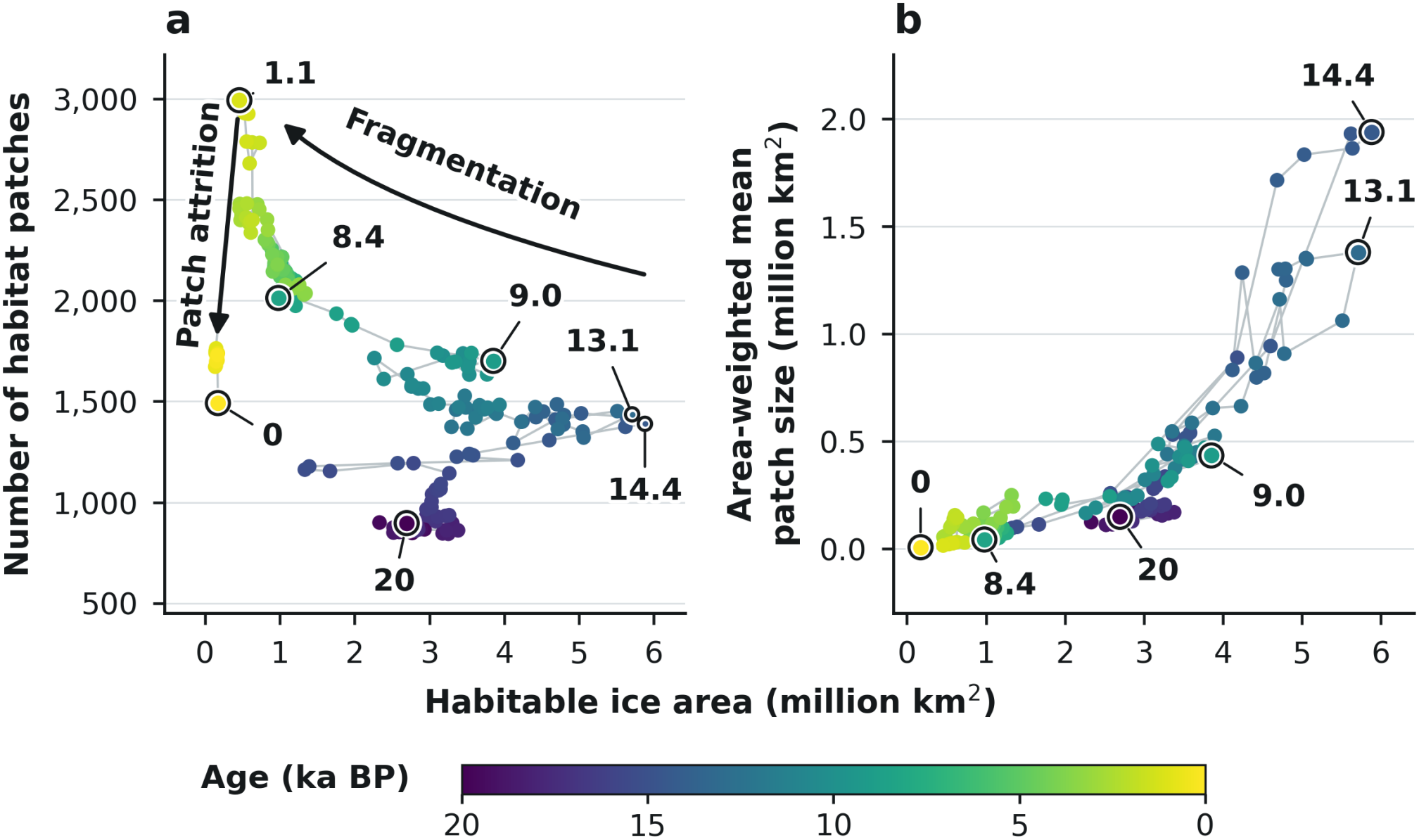
Fragmentation of the glacial biosphere since the Last Glacial Maximum. **a**, Number of habitat patches and b, area-weighted mean patch size, each plotted against global habitable ice area. Points represent all 201 centennial climatologies from 20 to 0 ka BP and are coloured by age; outlined points identify 20, 14.4, 13.1, 9.0, 8.4, 1.1 and 0 ka BP. Thin grey lines connect successive climatologies. Habitat comprises native-grid ice with fewer than 365 snow-cover days and at least one month with *tasmax* above 0 °C, with valid *tasmax* in all months. Patches are connected groups of 0.1° analysis cells containing qualifying habitat, using eight-neighbour connectivity to join cells along edges or corners. Areas retain summed native-grid habitat contributions. Area-weighted patch size is ΣAᵢ^2^/ΣAᵢ, where Aᵢ is the habitat area of patch i. Arrows indicate two distinct phases of habitat contraction. Initially, declining habitable ice area is accompanied by subdivision into an increasing number of smaller patches (fragmentation) until a threshold is reached at 1.1 ka BP, beyond which the complete loss of individual habitat patches (patch attrition) outpaces the formation of new patches through further fragmentation.

In the case of *Ancylonema* glacier algae, such mechanisms may contribute to the distribution and limited diversity of extant taxa. Despite evidence of cryptic diversity^47^, glacier algae have substantially lower described species richness than e.g. chlorophycean snow algae^5,49^ and occupy a deeply divergent lineage within the Zygnematophyceae^51^. Extant glacier algae may therefore represent a depauperate remnant of a formerly richer ice-adapted streptophyte assemblage, progressively filtered by habitat loss, shorter productive seasons and fragmentation. The widespread dominance of just two glacier algal species, particularly across the Northern Hemisphere^47^, raises the possibility that extensive deglaciation favoured fewer lineages with greater persistence, dispersal or establishment capacity. Meanwhile, geographically restricted lineages reported from the Southern Hemisphere^48,49^ may reflect long-term persistence in refugia and divergence under isolation. Whether these distributions reflect the contrasting regional histories of deglaciation reconstructed here remains to be tested. Although contemporary diversity likely reflects much longer evolutionary and cryospheric histories, our reconstructions identify post-LGM deglaciation as a potentially important mechanism of ecological filtering. Resolving its contribution requires broader genomic sampling and biogeographic analyses linked to deeper-time reconstructions of cryosphere change.

## Conclusions

Our reconstructions suggest that a glacial biosphere considerably more extensive and productive than that of today may have been a recurrent feature of Earth’s glaciated past. During the last deglaciation alone, extensive melt zones across Northern Hemisphere ice sheet complexes contributed to a global distribution of habitable surface ice approximately 34 times greater than today, with seasonal opportunities for growth more than three times longer across Northern Hemisphere ice. The potential for microbial modification of surface ice albedo, carbon and nutrient cycling and the provision of resources to connected ecosystems during past glaciations may thus have been substantially greater than is apparent from studies of the contemporary cryosphere. Whether biological amplification of ice melt was sufficient to influence the trajectory of deglaciation itself remains an open question. Whilst ongoing climate warming is expected to promote microbial proliferation across contemporary ice surfaces, our reconstructions place this anticipated expansion within the context of a 97% contraction in habitable ice area since the late glacial, accompanied by substantial habitat fragmentation and reduced seasonal opportunities for growth. Understanding the significance of this biome to the Earth System thus requires looking not only to the future of our diminishing cryosphere, but also backwards throughout Earth’s extensively glaciated past.

## Methods

### Reconstruction of global glacier and ice-sheet extent

To recreate the distribution of ice surfaces available for microbial colonisation since the LGM, we used the CHELSA-TraCE21k reconstruction of climate and glacier ice extent^33^, together with annual snow cover duration (SCD) from CHELSA-TraCE21k-centennial-bioclim^64^. CHELSA provides monthly climatologies downscaled from the TraCE-21ka simulation at 30 arc-second spatial resolution. We processed all 221 time slices and report here the 201 climatologies spanning 20 to 0 ka BP at nominal 100-year intervals. The 0 ka endpoint represents the 1900–1990 climatology rather than the current climate. For each time slice we simulated a single representative year, independently of the preceding climatology.

We used the glacier extent layer (*gle*) for each climatology to reconstruct changes in the distribution of glaciers and ice sheets through time. As *gle* does not capture the full extent of contemporary ice, we supplemented each layer with the same inventory of contemporary glaciers and ice sheets. For this, we combined glacier complexes from the Randolph Glacier Inventory^65^ with the Greenland Ice Mapping Project ice mask^66^ and the ITS_LIVE Antarctic ice extent for 14 March 2000^67^, restricting the latter to grounded ice using BedMachine Antarctica v4^68^. We rasterised these outlines to the native CHELSA grid on the basis of pixel centre and retained all pixels identified as ice by *gle* (*gle* = 1) or the inventory, counting overlaps only once. This assumes persistence of the contemporary ice footprint throughout the reconstruction.

Karger et al.^33^ note that interpolation of glacier surface elevations can give rise to areas of apparent ice only metres thick. In North America and Fennoscandia, we identified extensive areas where *gle* indicated the presence of ice, yet the reconstructed surface was indistinguishable in elevation from the terrain used in its construction. We therefore adopted a conservative approach globally, excluding pixels outside the contemporary inventory where the reconstructed surface elevation (*orog*) equalled that of the supplied GMTED2010 reference terrain^69^ rounded to the nearest metre. We assessed the effect of this approach on reconstructed North American ice extent by comparison with the North American Deglaciation Isochrones dataset (NADI-1; Supplementary Fig. 4)^45,46^. NADI-1 provides optimal, minimum and maximum ice extents constrained by mapped glacial landforms and geochronological evidence. We compared the 39 common ages from 20 to 1 ka BP at 500-year intervals within the combined footprint of all NADI-1 outlines, restricted to 35–84° N and 170–50° W and excluding Greenland. This showed how the unmodified *gle* product substantially overestimates the persistence of ice throughout much of the Holocene, retaining an average of 3.09 million km² between 7 and 2 ka BP, compared with 0.28 million km² in the optimal NADI-1 reconstruction. Exclusion of areas with no discernible relief reduced this estimate to 0.40 million km², reducing the mean absolute difference between reconstructions by 94% and bringing all 11 estimates within the minimum and maximum bounds of NADI-1 over this interval.

### Delineation of habitable supraglacial ice

Glaciers and ice sheets constitute a distinct, microbially dominated biome in which the seasonal availability of liquid water is fundamental to biological activity^2^. On glacier and ice-sheet surfaces, the coincidence of liquid water and sunlight during summertime melt seasons supports substantial primary production and associated microbial activity^4^. To reconstruct the extent and distribution of this habitat since the LGM, we therefore identified seasonally exposed ice surfaces experiencing thermal conditions conducive to melt.

For each climatology, we first identified ice pixels experiencing fewer than 365 days of snow cover. As the absence of snow does not necessarily indicate surface melt, particularly in cold, arid regions of the Antarctic interior, we further defined habitable ice as pixels in which the monthly mean of daily maximum near-surface air temperature (*tasmax*) exceeded 0 °C for at least one month. To distinguish environments offering relatively brief or prolonged seasonal opportunities for microbial growth, we subsequently classified habitable ice according to the number of months meeting this temperature criterion (1, 2–3, 4–6 or 7–12 months; Fig. 2). These classes indicate the duration of thermal conditions conducive to surface melt, rather than the duration of melt itself, as the precise coincidence of positive air temperatures and ice exposure cannot be determined directly from annual SCD.

Habitable surface ice was delineated in this manner independently for each climatology at the native CHELSA spatial resolution of 30 arc-seconds, prior to any spatial aggregation, retaining only pixels with valid SCD and all 12 monthly *tasmax* values. Pixel areas were calculated using spherical geometry to account for latitudinal variation in grid cell area (mean Earth radius = 6,371 km). Total ice area, habitable ice area and the contribution of each thermal class were subsequently quantified globally and independently for each hemisphere. We calculated the proportion of total ice area classified as habitable for each climatology before deriving the temporal mean and standard deviation across the 201 climatologies.

### Simulation of a glacial biosphere

To explore the implications of dynamic habitable surface ice environments on the presence and productivity of the glacial biosphere since the LGM, we selected *Ancylonema* glacier algae as a representative group of supraglacial primary producers. Glacier algae are ubiquitous across contemporary melting glacier and ice-sheet surfaces where their summertime blooms support diverse and active microbial communities^4,26,49,50,60^. Furthermore, phylogenomic reconstructions place the divergence of the *Ancylonema* lineage some 520–455 million years ago^51^, substantially predating the interval considered here. Glacier algae also represent one of the few components of the glacial biosphere for which empirically parameterised models of seasonal biomass production are available at the ice-sheet scale^52^.

For this, we adapted the glacier algal bloom model GA_BLOOM recently applied across the contemporary Greenland Ice Sheet^52^ to simulate potential seasonal biomass production globally for each CHELSA centennial climatology. We retained the growth and loss formulations described by Williamson & Tedstone^52^, assuming comparable physiological responses of past and contemporary glacier algal assemblages and a ubiquitous initial seed population of 179 ng DW ml⁻¹. Simulations were initialised independently for each climatology on 1 January and 1 July in the Northern and Southern Hemispheres, respectively. Our intention was not to reconstruct the realised distribution and magnitude of individual glacier algal blooms since the LGM, but rather to provide a first-order assessment of the potential for primary production across melting ice surfaces and how this varies with the changing geographical extent and seasonal availability of supraglacial habitat.

### Reconstruction of daily environmental forcing

GA_BLOOM constrains daily biomass production according to the proportion of each day experiencing temperatures conducive to melt, sufficient light for photosynthesis and exposure of the underlying ice surface^52^. To reconstruct these conditions, we extracted monthly means of daily minimum (*tasmin*) and maximum (*tasmax*) near-surface air temperature and monthly precipitation totals (*pr*) from CHELSA-TraCE21k-centennial, together with annual snow cover duration (*scd*) from CHELSA-TraCE21k-centennial-bioclim. For each climatology, environmental variables were aggregated to 0.1° spatial resolution using ice-area-weighted means across 12 × 12 native CHELSA pixels and subsequently used to reconstruct daily environmental conditions for a representative 365-day year. Simulations were performed across all ice with complete environmental data, independently of the monthly habitat classification described above.

Daily minimum and maximum air temperatures were estimated by cubic spline interpolation of monthly *tasmin* and *tasmax* values, with daily mean temperatures approximated from their midpoint. We assumed a sinusoidal diurnal temperature cycle between these extrema, with maximum temperatures occurring at 15:00 local solar time. As annual SCD provides no information on the timing of ice exposure, we used reconstructed daily temperature and precipitation to identify the period of each year most conducive to snow removal. Following Paulsen & Körner ^70^ and Brun et al.^71^, monthly precipitation totals were distributed across the month as discrete, temperature-dependent precipitation events, with precipitation at temperatures below 0°C assigned as snow. Daily snowmelt potential was subsequently estimated from positive air temperatures and rainfall, less fresh snowfall. We applied a 15-day running mean to the resulting daily balance and assigned the prescribed number of snow-free days (365 − SCD) to the continuous period with the greatest cumulative snowmelt potential, allowing exposure to extend across calendar years. In the absence of hourly irradiance data, solar elevation was used as a proxy for photosynthetically available light. Daily photoperiods above a prescribed solar elevation were calculated as a function of latitude and palaeo-orbital parameters specific to each climatology^72^. Productive hours were subsequently calculated from the coincidence of favourable temperature and light conditions on snow-free ice, requiring a minimum of 2 h of qualifying illumination per day.

### Ensemble parameterisation

Following Williamson & Tedstone^52^, we adopted a quasi-Monte Carlo ensemble approach to accommodate uncertainty in model parameterisation. We generated 64 parameter combinations using a scrambled Sobol sequence, sampling triangular distributions for air temperature (0, 0.5, 1°C) and solar elevation (0, 5, 10°) thresholds for growth, and daily fractional biomass loss (5, 10, 15%), representing the minimum, mode and maximum of each distribution, respectively. To accommodate the substantially higher glacier algal abundances recently reported from north-western Greenland, averaging 8.1 × 10⁵ cells ml⁻¹ across the Qaanaaq Ice Cap in August 2023^73^, we additionally allowed maximum potential daily biomass production (*K*) to exceed that of the original Greenland parameterisation. For this, we sampled a log-uniform distribution of multipliers ranging from 1 to 64 times the published *K* (2,937 ng DW mL⁻¹), which allowed a small proportion of ensemble members (11 of 64) to achieve the high glacier algal abundances (>10⁶ cells mL⁻¹) reported73. Identical parameter combinations were applied across all locations and climatologies, with model outputs summarised using ensemble medians and interquartile ranges.

### Glacier algal biomass production and bloom phenology

To produce regional summaries of glacier algal biomass production, we delineated nine mutually exclusive geographical regions (Fig. 3), assigning grid cells according to their centres and holding regional boundaries constant throughout the simulations. We distinguished North America, including the Canadian Arctic Archipelago, from Greenland and Iceland, which we grouped together. Across Eurasia, we delineated four regions: northern Europe and the Russian Arctic; the mountain ranges of Europe and western Asia; High Mountain Asia (24–46° N, 60–110° E); and northern and eastern Asia. We divided the Andes at 18° S into the northern and tropical Andes and the central and southern Andes. Remaining Southern Hemisphere ice, including Antarctica, New Zealand and the sub-Antarctic islands, was grouped into a single region.

To distinguish the biomass present on the ice surface at any one time from that produced over the course of a melt season, we estimated both peak standing biomass and seasonal biomass production. Following Williamson & Tedstone^52^, we converted biomass concentrations (ng DW mL⁻¹) to standing stocks (tonnes DW) using the relationship between sampled ice area and meltwater volume established in south-western Greenland (1.061 L m⁻²)^16^, accounting for the ice-covered area (km²) of each grid cell. We calculated peak regional standing biomass (tonnes DW) as the maximum daily sum across each region, including the initial population. In contrast, we estimated seasonal biomass production (tonnes DW yr⁻¹) by summing positive daily increments in biomass following losses, thus excluding the initial population but accounting for renewed growth following periods of biomass loss. For each ensemble member, we integrated annual regional biomass production between 20 and 0 ka BP using the trapezoidal rule, weighting the two endpoints by 50 years and intervening climatologies by 100 years each. We subsequently calculated median cumulative biomass production (Mt DW) for each region across the 64 ensemble members.

To examine changes in seasonal opportunities for growth, we compared bloom development at the LGM, the late-glacial and early-Holocene maxima in habitable ice area and the 0-ka endpoint (20, 14.4, 9.0 and 0 ka BP, respectively; Fig. 4). We additionally examined the 15 ka BP climatology to resolve changes in Southern Hemisphere bloom phenology between 15 and 14.4 ka BP. We identified blooming cells as those experiencing at least one productive day and attaining a biomass on exposed ice exceeding the initial population. We subsequently quantified productive season length as the total number of days experiencing productive hours following Williamson & Tedstone^52^. For each ensemble member and hemisphere, we calculated the ice-area-weighted median productive season length (days), absolute latitude (°) and ice-surface elevation (m a.s.l.) of blooming cells, alongside total seasonal biomass production (tonnes DW yr⁻¹) across all modelled ice. We subsequently calculated the median of each metric across the 64 ensemble members.

### Radiative-transfer modelling of biological ice darkening

To approximate the contribution of simulated glacier algal blooms to bare-ice darkening, we simulated broadband albedo in the presence and absence of algae using the BioSNICAR radiative-transfer model^25,74–77^ with empirical glacier algal optical properties of Chevrollier et al^78^. For each grid cell and day of ice exposure, we converted ensemble-median standing biomass concentrations (ng DW mL⁻¹) to cell abundances (cells mL⁻¹), assuming a cellular dry weight of 0.84 ng^52^. We distributed algae uniformly throughout the upper 2 cm of simulated ice or concentrated them within the upper 1 mm, conserving total cell abundance per unit area between runs. We paired each simulation with an algal-free control of identical ice structure and illumination, excluding mineral dust and cryoconite from both treatments.

To account for variability in the physical structure of weathered glacier ice^79^, we selected three ice profiles yielding algal-free broadband albedos ranging 0.47 to 0.60. The first comprised 1 cm of granular ice (500 kg m⁻³, grain radius 1 mm) overlying dense ice (915 kg m⁻³, bubble radius 0.1 mm). The remaining profiles comprised 5 mm of granular ice (500 kg m⁻³, grain radius 3 mm) overlying either 3 cm of porous ice (650 kg m⁻³, bubble radius 3 mm) or 10 cm of porous ice (750 kg m⁻³, bubble radius 1 mm), both underlain by dense ice (900 kg m⁻³, bubble radius 0.3 mm). Basal ice layers were 40 m thick in all configurations. We combined these six configurations with solar zenith angles of 20°, 40° and 60° and direct mid-latitude summer and winter irradiance spectra, yielding 36 optical scenarios.

For each optical scenario, we generated BioSNICAR lookup tables spanning the full range of simulated glacier algal abundances, verifying logarithmic interpolation against direct simulations to within 0.0005 absolute broadband albedo. We calculated daily biological darkening as the difference in broadband albedo between paired simulations with and without algae. To estimate mean seasonal darkening, we averaged daily albedo reductions over the snow-free period in each grid cell, weighting cell means by their respective areas of habitable ice.

To account for differences in the magnitude, duration and spatial extent of biological darkening between regions and climatologies, we calculated an area- and time-integrated measure of albedo reduction (Fig. 3). For each grid cell, we summed daily absolute albedo reductions across the snow-free period (albedo-days), multiplied this by the area of habitable ice within the cell (km²) and summed across each region. For example, a sustained albedo reduction of 0.2 over 50 days across 100,000 km² of habitable ice would yield one million km² albedo-days. We calculated regional totals independently for each of the 36 optical scenarios before deriving the median for each climatology. This metric allows comparison of the cumulative potential for biological darkening across contrasting ice distributions and melt seasons.

### Fragmentation of habitable ice

Finally, to assess whether habitat loss was accompanied by fragmentation, we identified contiguous patches of habitable ice globally for each climatology. We defined patches using eight-neighbour connectivity, whereby adjacent 0.1° grid cells containing habitable ice were connected if they shared an edge or corner, allowing continuity across the 180° meridian. We additionally tested sensitivity to diagonal connections using four-neighbour connectivity (shared edges only). In both cases, we calculated patch area (km^2^) by summing the areas of constituent habitable ice pixels at native CHELSA resolution. As both the disappearance of isolated patches and the coalescence of previously disconnected habitat reduce patch number, we examined changes in total habitable ice area alongside changes in patch number and area-weighted mean patch size (Fig. 5), the latter calculated as:

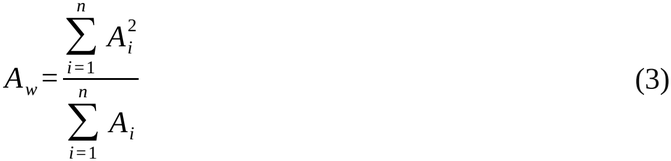

where *A_w_* is the area-weighted mean patch size (km^2^), *A_i_* is the area of patch *i* (km^2^) and *n* is the total number of patches. This metric represents the expected size of the patch containing a randomly selected point within the total habitable ice area. As spatially distinct areas of habitat within individual 0.1° grid cells cannot be resolved, our approach likely underestimates patch numbers and overestimates patch sizes. These metrics describe the spatial continuity of potential habitat rather than biological connectivity or dispersal between ice masses.

## Data availability

All data generated in this study will be made publicly available on publication of this work. The third-party datasets used in the reconstructions are available from the repositories cited in the Methods.

## Code availability

All code used to reconstruct habitable ice, simulate glacier algal blooms and ice darkening, and analyse and visualise the results will be made publicly available on publication of this work.

## Funding and acknowledgements

C.J.W. was supported by The Leverhulme Trust through a Research Fellowship award “PaleoBloom” (RF-2025-532/2).

## Notes

### Competing Interest Statement

The authors have declared no competing interest.

