## Supplementary Material for "The rise and fall of the glacial biosphere since the last glacial maximum"


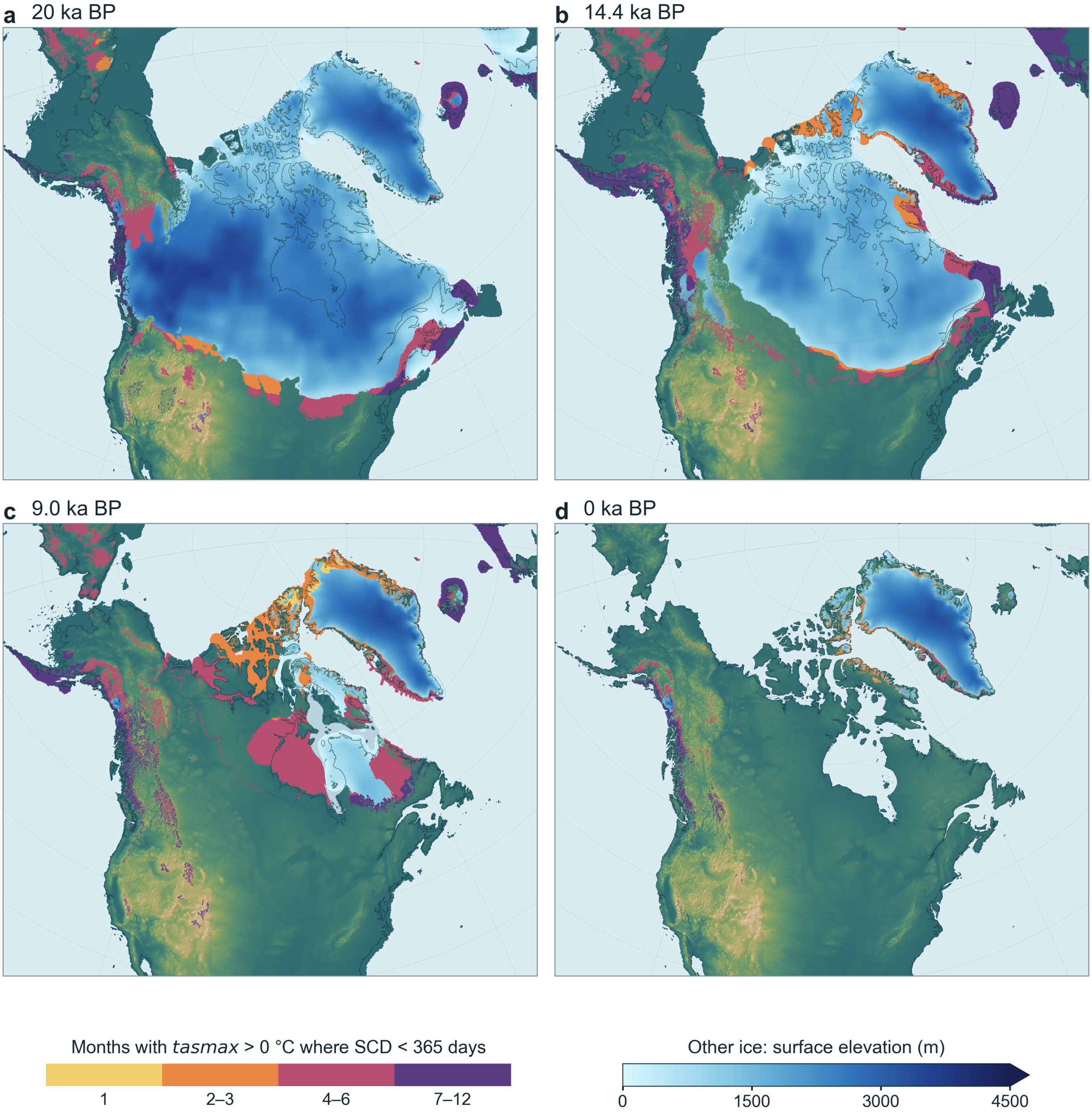



**Supplementary Fig. 1 | Distribution of habitable ice across North America and Greenland.** a–d, Reconstructed ice cover at 20, 14.4, 9.0 and 0 ka BP, respectively. Colours distinguish areas with 1, 2–3, 4–6 or 7–12 months in which the monthly mean daily maximum air temperature (*tasmax*) exceeded 0 °C on ice with fewer than 365 snow-cover days (SCD). Blue shading indicates the surface elevation of other ice. In each 0.1° cell containing habitat, we show the class occupying the largest habitable area at native resolution. Shaded relief shows CHELSA orography for each climatology. Modern coastlines are shown for orientation.

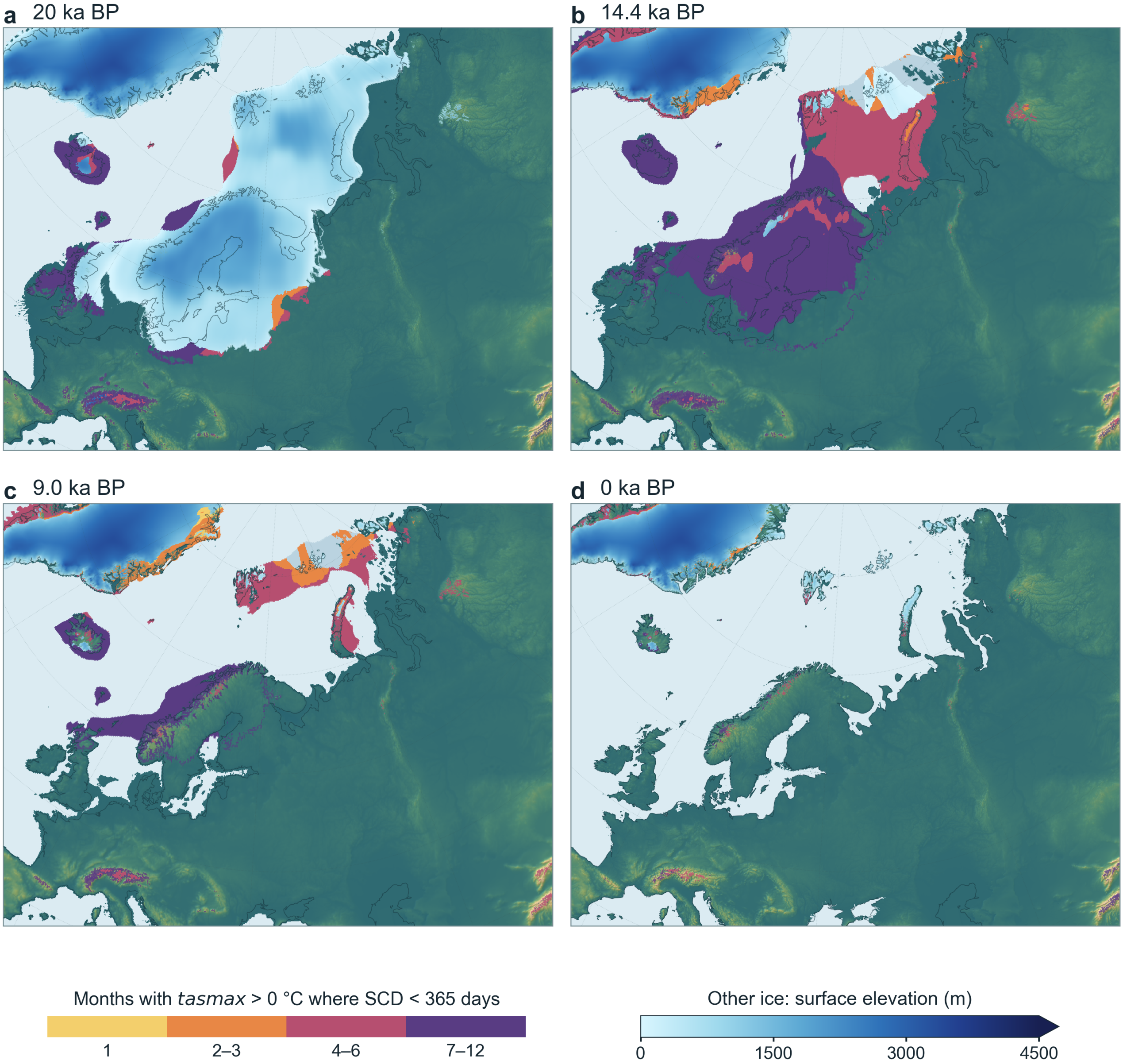


**Supplementary Fig. 2 | Distribution of habitable ice across northern Europe and the Russian Arctic.** a–d, Reconstructed ice cover at 20, 14.4, 9.0 and 0 ka BP, respectively. Colours distinguish areas with 1, 2–3, 4–6 or 7–12 months in which the monthly mean daily maximum air temperature (*tasmax*) exceeded 0 °C on ice with fewer than 365 snow-cover days (SCD). Blue shading indicates the surface elevation of other ice. In each 0.1° cell containing habitat, we show the class occupying the largest habitable area at native resolution. Shaded relief shows CHELSA orography for each climatology. Modern coastlines are shown for orientation.

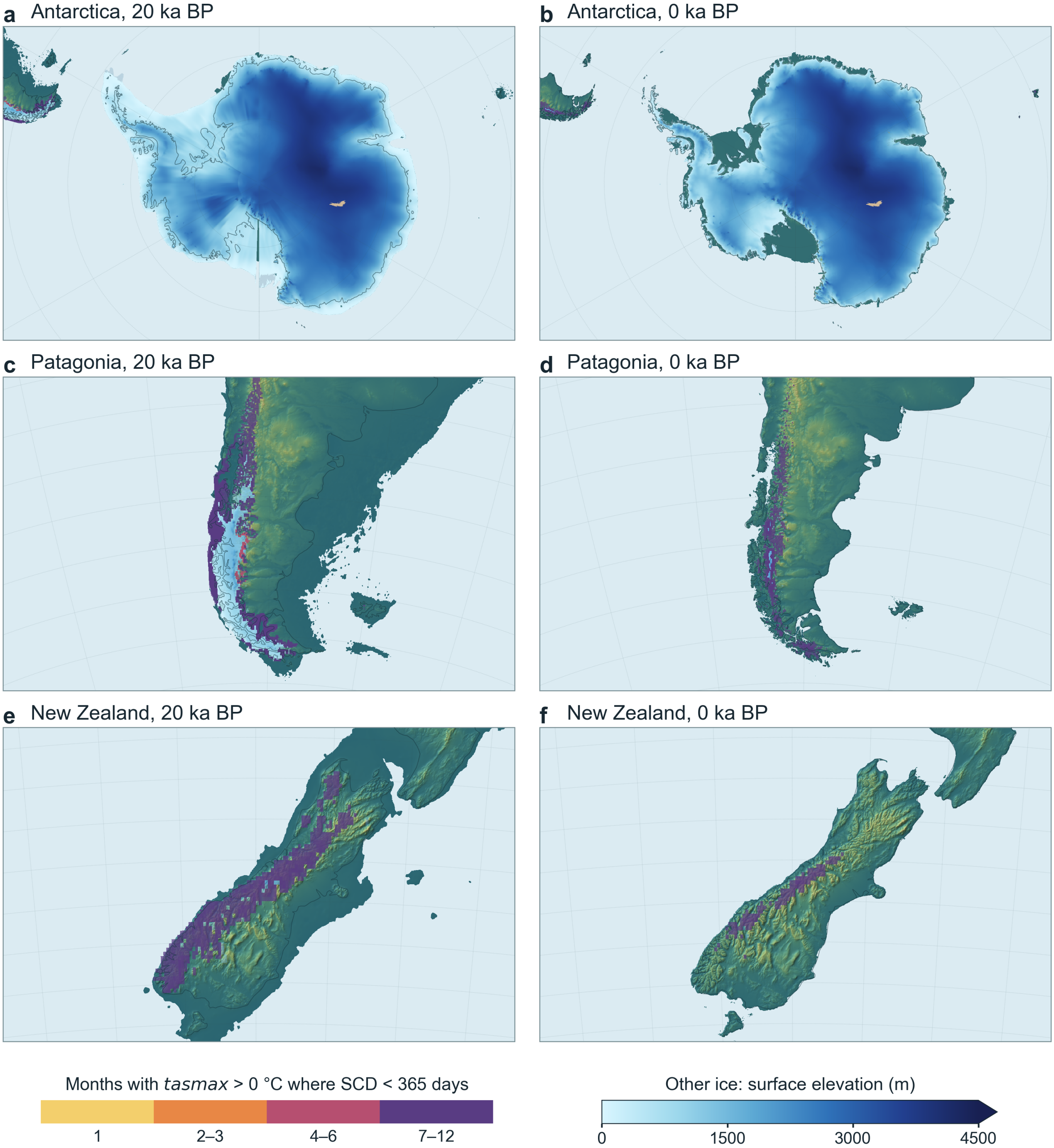


**Supplementary Fig. 3 | Changes in habitable ice across the Southern Hemisphere.** a–f, Antarctica (a,b), Patagonia (c,d) and New Zealand (e,f) at 20 ka BP (left) and the 0-ka endpoint (right). Map scales differ between rows. Colours distinguish areas with 1, 2–3, 4–6 or 7–12 months in which the monthly mean daily maximum air temperature (*tasmax*) exceeded 0 °C on ice with fewer than 365 snow-cover days (SCD). Blue shading indicates the surface elevation of other ice. In each 0.1° cell containing habitat, we show the class occupying the largest habitable area at native resolution. Shaded relief shows CHELSA orography for each climatology. Modern coastlines are shown for orientation.

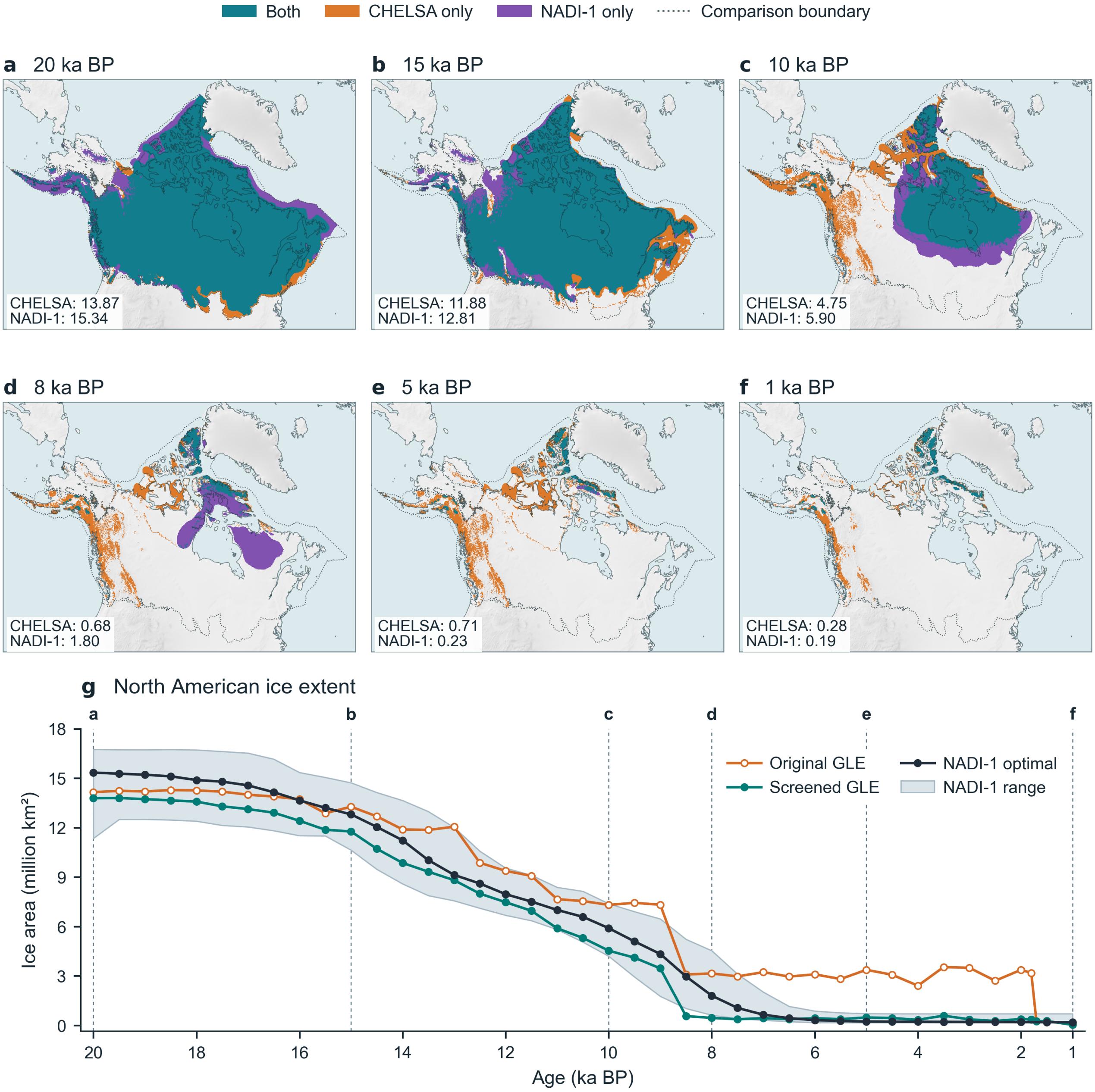



**Supplementary Fig. 4 | North American ice extent compared with the North American Deglaciation Isochrones (NADI-1).** a–f, Ice in the screened CHELSA reconstruction including the contemporary inventory and in the optimal NADI-1 reconstruction at 20, 15, 10, 8, 5 and 1 ka BP.[1,2] Colours distinguish 0.1° cells containing ice in both reconstructions or in only one. Labels give ice area (million $km^2$) calculated at native resolution within the dotted boundary, excluding Greenland. g, To isolate the effect of excluding ice with no discernible relief, we compare original and screened CHELSA glacier extent (*gle*) before adding the contemporary inventory. Shading spans the NADI-1 minimum and maximum estimates. Letters mark the mapped ages.

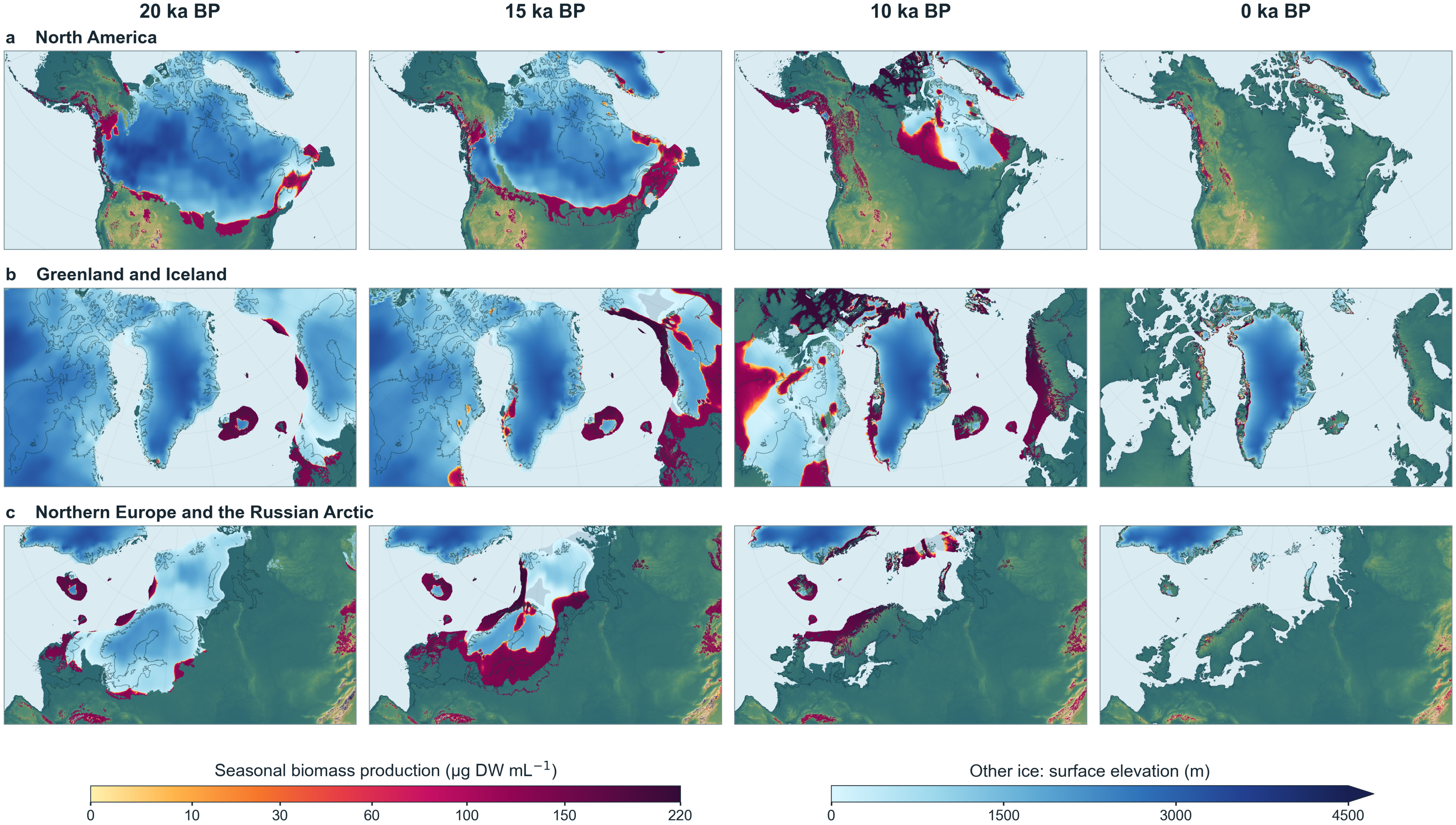


**Supplementary Fig. 5 | Glacier algal biomass production across the northern ice sheets.** a–c, North America (a), Greenland and Iceland (b) and northern Europe and the Russian Arctic (c) at 20, 15, 10 and 0 ka BP. Colours show the median across 64 simulations of the sum of positive daily increments in glacier algal biomass after losses, excluding the initial population. Production is expressed per unit volume of meltwater for a representative year (μg dry weight, DW, $mL^{-1}$). We show positive production in 0.1° cells containing habitable ice. The colour scale is nonlinear and common to Supplementary Figs. 5–7. Blue shading shows the elevation of other ice.

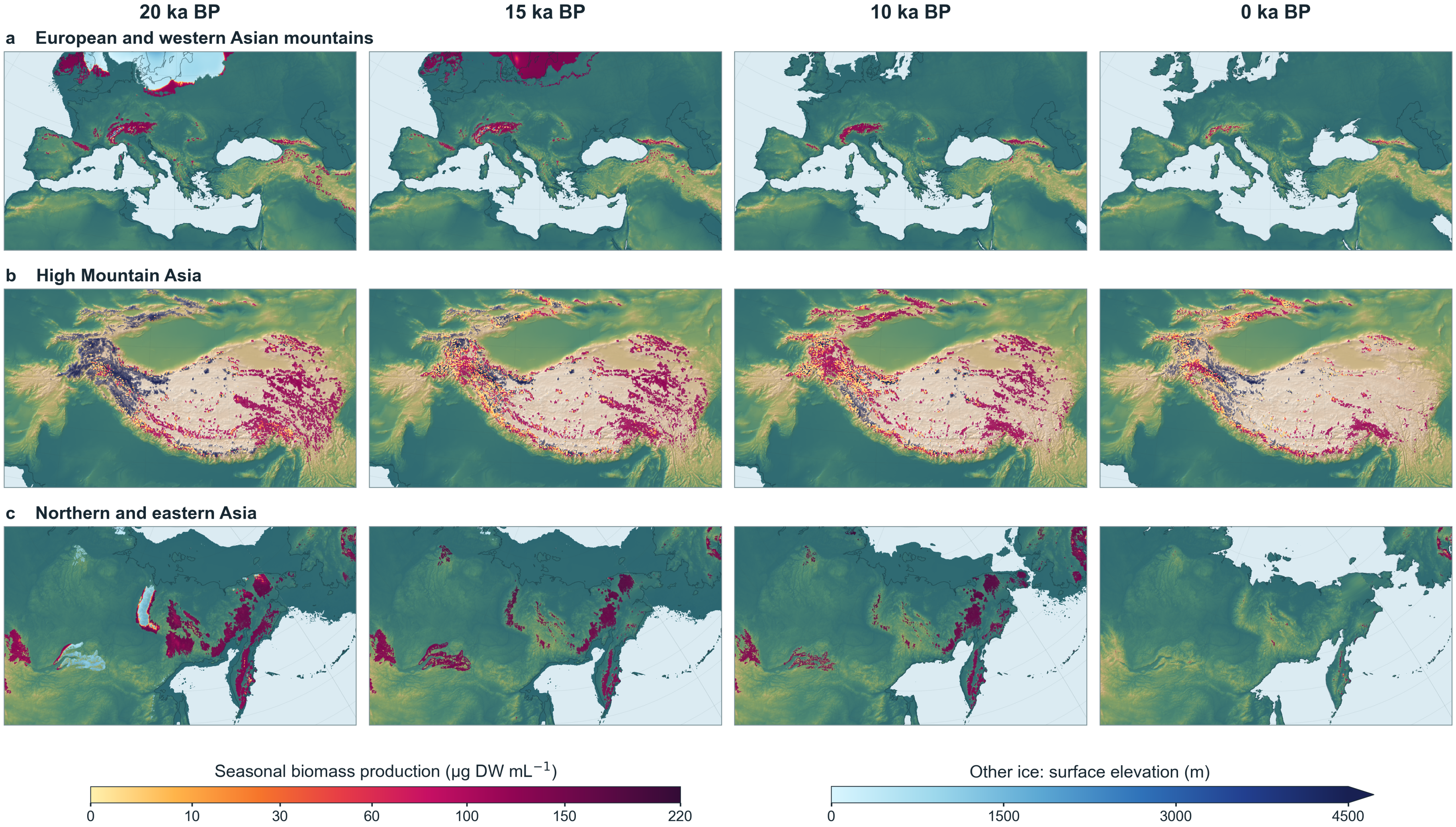


**Supplementary Fig. 6 | Glacier algal biomass production across Eurasian mountain ranges.** a–c, The mountains of Europe and western Asia (a), High Mountain Asia (b) and northern and eastern Asia (c) at 20, 15, 10 and 0 ka BP. Colours show the median across 64 simulations of the sum of positive daily increments in glacier algal biomass after losses, excluding the initial population. Production is expressed per unit volume of meltwater for a representative year (µg dry weight, DW, $mL^{-1}$). We show positive production in 0.1° cells containing habitable ice. The colour scale is nonlinear and common to Supplementary Figs. 5–7. Blue shading shows the elevation of other ice.

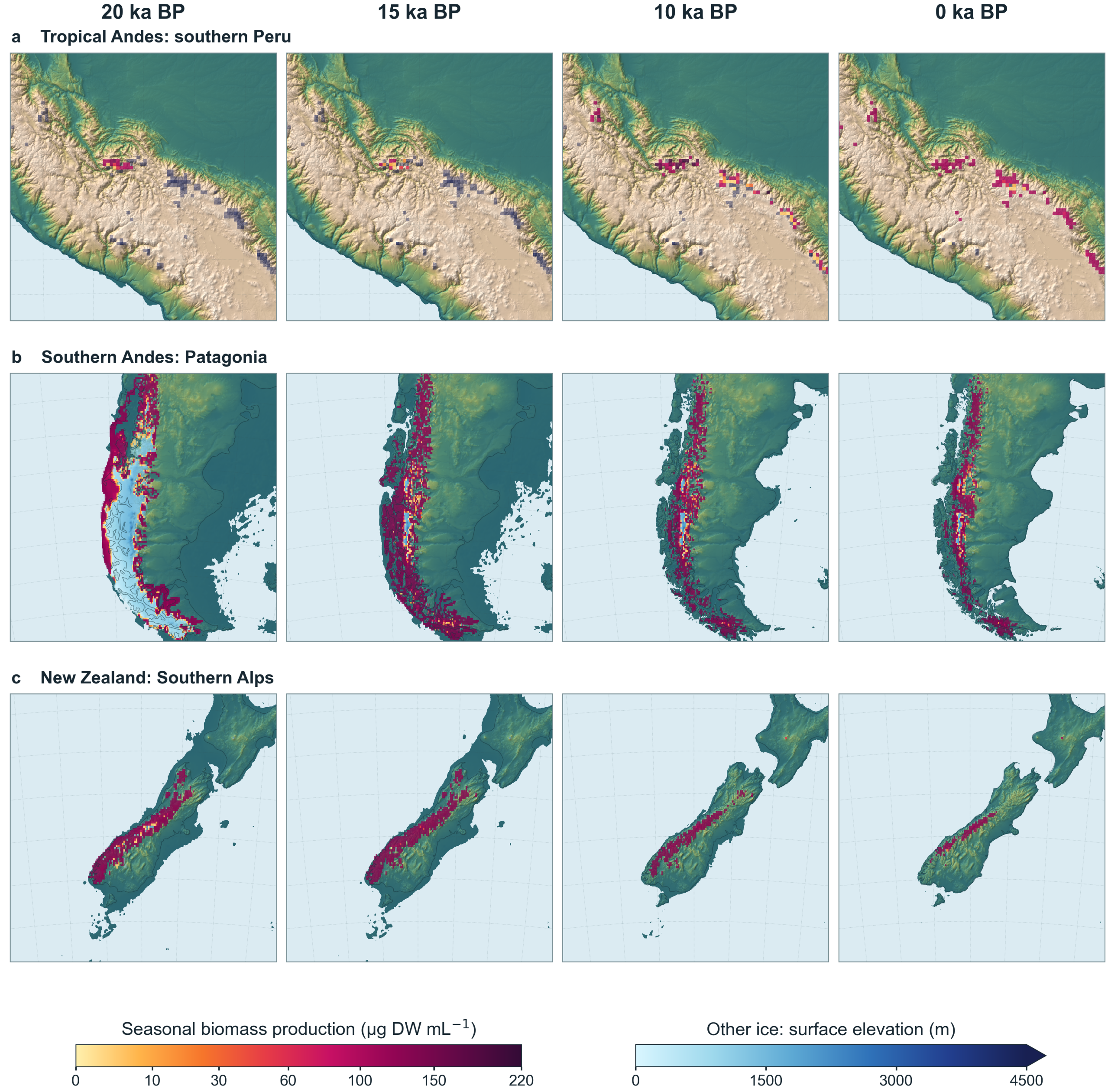


**Supplementary Fig. 7 | Glacier algal biomass production in the Andes and New Zealand.** a–c, The tropical Andes of southern Peru (a), Patagonia (b) and the Southern Alps of New Zealand (c) at 20, 15, 10 and 0 ka BP. Colours show the median across 64 simulations of the sum of positive daily increments in glacier algal biomass after losses, excluding the initial population. Production is expressed per unit volume of meltwater for a representative year (µg dry weight, DW, $mL^{-1}$). We show positive production in 0.1° cells containing habitable ice. The colour scale is nonlinear and common to Supplementary Figs. 5–7. Blue shading shows the elevation of other ice. Map scales differ between rows. The model does not resolve individual glaciers in narrow mountain valleys.
